# Tracing the exon-shuffling signature of LRR-ROCO receptors across brown algae

**DOI:** 10.64898/2026.12.18.775349

**Authors:** Joan LLuis Pons Ramon, Olivier Godfroy, Serena Testi, Delphine Scornet, Alexander Schober, Agnieszka Lipinska, Mark Cock, Claire Gachon, Yacine Badis

## Abstract

LRR-ROCO proteins are unusually numerous in brown algal genomes and have been proposed as putative pathogen receptors in the model alga *Ectocarpus*, where their LRR domains appear to diversify through exon shuffling. Here we explored how widespread this shuffling signature is across brown algae and their close relatives. A phylogeny of ROCO domains resolves two strongly supported LRR-ROCO clades that predate the origin of brown algae. Copy number fell from about 30 loci per genome in *Ectocarpus* to 3 in *Fucus serratus*. We scanned six-frame translations of 28 genomes (23 Phaeophyceae and 5 related stramenopiles) with Phaeophyceae-specific LRR profile HMMs and mapped the hits onto gene models. LRR units encoded on the strand opposite to LRR-ROCO loci were found only in the Ectocarpales. Clustering near-identical LRR units shared between loci revealed a conserved shuffling unit. It consists of a 72-bp LRR core flanked by intronic arms whose conservation decays with distance from the exon, interrupted by a palindromic motif in both arms. Profiles built from these arms found 100–400 homologous units per Ectocarpales genome. Most of these units were arranged in arrays within LRR domains, and about 42% lay in antisense orientation. Kelps had roughly ten times fewer hits, and several species had none. The shuffling signature occurs in both clades but only in a subset of Ectocarpales genes. This suggests that exon shuffling is a recent, lineage-specific mechanism of diversifying the LRR domain of these putative immune receptors.

## Introduction

Complex multicellularity has arisen independently in only a few eukaryotic lineages: animals (Metazoa), fungi, land plants (Embryophyta), red algae (Florideophyceae) and brown algae (Phaeophyceae). All of these lineages are targeted by pathogens, and all of them display some form of innate immunity based on the recognition of exogenous molecules. However, these systems are only well described in animals and land plants, leaving immune receptors largely uncharacterized in the remaining lineages. The LRR-GTPases, or LRR-ROCOs, combine a conserved ROCO core (a Roc GTPase domain and a COR dimerization module ) with a leucine-rich repeat (LRR) domain. Each LRR unit is 24 residues long, and together they stack into a curved solenoid that provides a versatile surface for molecular recognition. This motif recurs in immune receptors across diverse lineages (Zambounis et al., 2012). In humans, one of their few LRR-ROCO proteins is implicated in Parkinson’s disease, which has driven detailed structural work on its activation and regulation (Dinatale et al., 2025). Brown algae carry an unusually large number of these genes when compared with other lineages (Cock et al., 2010; Teng et al., 2024). Working on *Ectocarpus* sp. 32, Zambounis and colleagues (Zambounis et al., 2012) showed that the family expands by duplication with high birth and death rates, and that its LRR domain has a distinctive architecture: one repeat per exon, degenerate LRR exons scattered through introns and on the opposite strand, elevated recombination across the domain, variable repeat numbers among recently duplicated genes, and positive selection on solvent-exposed residues. Together these observations suggested an exon-shuffling mechanism driving LRR diversification, and led to LRR-ROCOs being proposed as pathogen receptors in this model alga.

## Methods

### LRR search through the six-frame translation of the genomes

In order to detect any LRR exons, we scanned the 6-frame translation of the genomes with 3 different Phaeophyceae-specific LRR Hidden Markov Model Profiles (pHMM). We found that the minimum trusted cutoff to reliably detect a single LRR exon with our pHMM was a bit score of 13. The pipeline to automate this process can be found in (https://github.com/jllpons/tgscan).

### Intersections between LRR hits and gene models

Profile hits were then written as genomic coordinates and intersected with gene models, classifying each hit as: falling in an exon, in an intron, or on the opposite strand of the gene. Genes carrying hits on both an exon and the opposite strand were taken as candidates for exon shuffling. The pipeline to automate this process can be found in (https://github.com/jllpons/gffctx).

### Homology identification in shared LRR units

We used mmseqs2 (Steinegger & Söding, 2017) to cluster all of the pHMM LRR hits at 90% similarity over 100% of the sequence. LRR units were extracted from clusters present in multiple loci, with their sequence extended until the next adjacent exon. These “intron::lrr_unit::intron” segments were then aligned. Two pHMM models, one from each “intron” arm, were generated from the “intron::lrr_unit::intron” constructs following Dfam recommendations (Storer et al., 2021). These profiles were used to search for additional homologous sequences. Loci displaying termini homology in their intronic regions was also detected with (https://github.com/jllpons/gffctx).

### Phylogenetic analysis of the LRR-ROCO family

Phylogenies were inferred for the ROCO (Roc–COR-A–COR-B) domains. Domain regions were extracted using the hmmsearch envelope coordinates. The region ran from the start of Roc to the end of COR-B. Fragments were aligned with MAFFT v7 L-INS-i (Katoh & Standley, 2013). Alignments were trimmed with ClipKIT v2 (Steenwyk et al., 2020) in two steps. First, terminal columns with >10% gaps were removed (gappy mode, -g 0.1, --ends_only). Second, kpic-smart-gap mode was applied. Kinase trimming consisted of a simple step, using kpic-gappy mode and removal of columns with >50% gaps. Maximum-likelihood trees were inferred with IQ-TREE v3 (Nguyen et al., 2015). The best-fit model was selected by ModelFinder under BIC. Branch support was assessed with 1,000 ultrafast bootstrap replicates with NNI optimisation (UFBoot2, --bnni) and 1,000 SH-aLRT replicates. Trees were rooted on the outgroup sequences and visualized with ggtree v3 (Xu et al., 2022).

### Datasets

All sequence information was obtained from the phaeoexplorer project (https://phaeoexplorer.sb-roscoff.fr/home/) (Denoeud et al., 2024). Genomes and gene models used in the genome-scale analysis were *Ectocarpus* sp. 32, *Ectocarpus siliculosus, Ectocarpus subulatus, Ectocarpus crouaniorum, Ectocarpus fasciculatus, Pleurocladia lacustris, Scytosiphon promiscuus, Chordaria linearis, Porterinema fluviatile, Pylaiella littoralis, Saccharina latissima, Saccharina japonica, Macrocystis pyrifera, Undaria pinnatifida, Alaria esculenta, Fucus serratus, Ascophyllum nodosum, Sargassum fusiforme, Saccorhiza polyschides, Desmarestia herbacea, Dictyota dichotoma, Halopteris paniculata, Choristocarpus tenellus, Schizocladia ischiensis, Chrysoparadoxa australica, Tribonema minus, Phaeosaccion multiseriatum and Heterosigma akashiwo*. Species used in the LRR-ROCO phylogenetic tree were extracted from the proteomes of *Ascophyllum nodosum, Chrysoparadoxa australica, Dictyota dichotoma, Ectocarpus crouaniorum, E. fasciculatus, E. siliculosus, Ectocarpus* sp. 32, *Fucus serratus, Halopteris paniculata, Macrocystis pyrifera, Phaeosaccion multiseratum, Saccharina japonica* and *Scytosiphon promiscuus*.

## Results & Discussion

### Phylogeny of the LRR-ROCO family

We gathered all the LRR-ROCO proteins from 28 species, and aligned their ROCO domain (Roc–COR-A–COR-B). A maximum-likelihood tree was inferred from this alignment (Figure 1). The tree defines two large, strongly supported clades of Phaeophyceae LRR-ROCOs (SH-aLRT ≥ 80%, UFBoot ≥ 95%). C*hrysoparadoxa australic*a and *Phaeosaccion multiseriatum* belong to lineages that diverged before brown algae, but still contain a few LRR-ROCOs. The presence of these sequences in early-diverging positions on both clades suggests that the split of the family had already occurred before brown algae emerged. LRR-ROCO copy number falls sharply with distance from Ectocarpaceae, with ∼30 loci per genome in the *Ectocarpus* spp. and *S. promiscuus*, against 16 in *D. dichotoma*, 8 in *S. japonica* and 3 in *F. serratus*.

**Figure 1:**
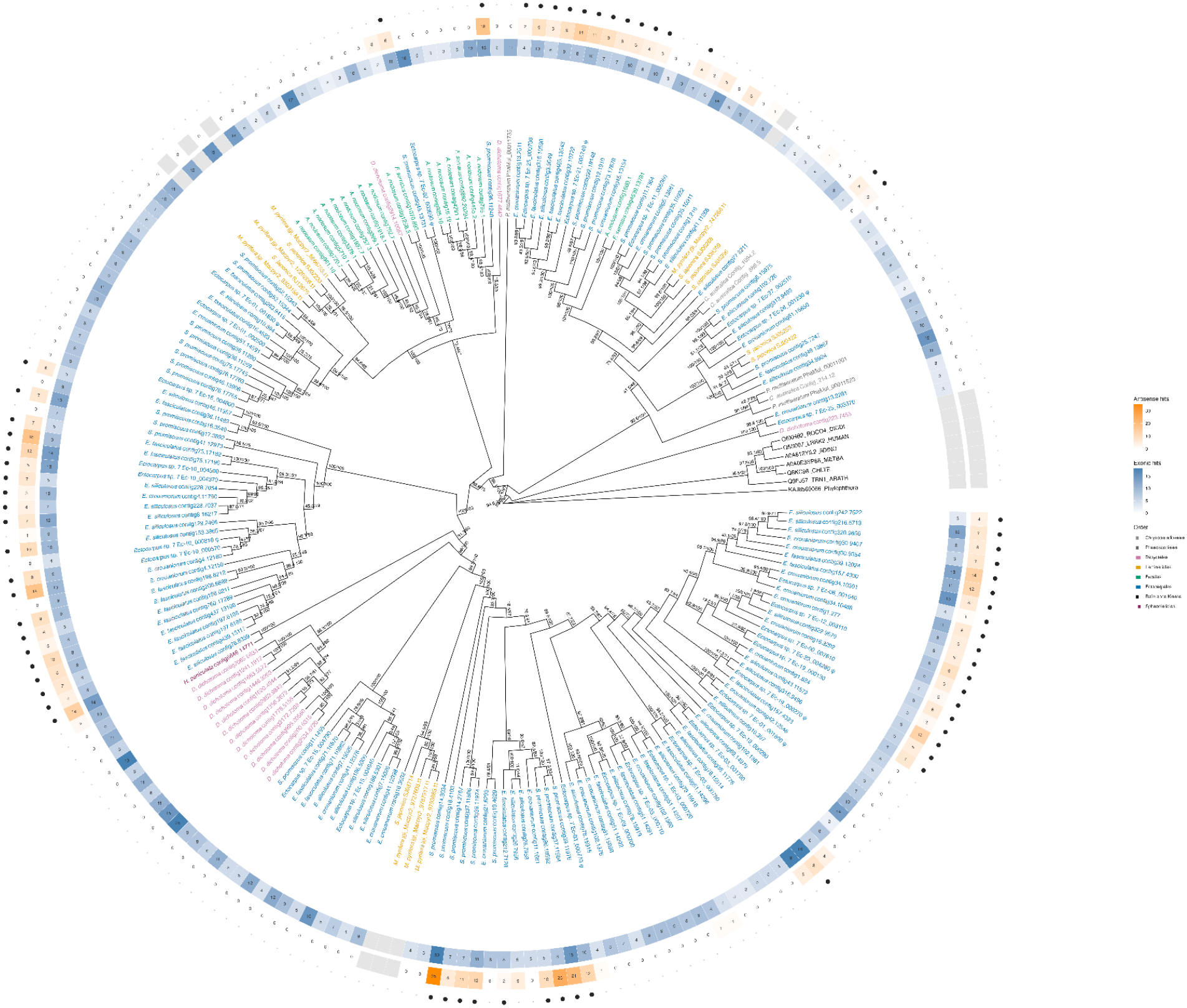
Maximum-likelihood tree of the ROCO domains of 170+ brown algal loci. Software was iqtree3, model was JTT+F+I+R7. Tiles give the number of LRR profile hits intersecting an exon (blue) or the opposite strand (orange); black circles mark loci where introns show homology to the shuffling unit termini

### LRR units on the opposite strand are restricted to Ectocarpales

Deactivated LRR units that are found on the opposite strand of some loci are a defining feature of the LRR-ROCO family (Zambounis et al., 2012). To locate such units independently of gene annotation, the six-frame translations of 23 Phaeophyceae genomes and 5 close relatives were scanned with our LRR pHMMs, and each hit was classified as falling in an exon, in an intron, or on the opposite strand of a gene. The per-locus counts are shown around the tree (Figure 1; blue tiles, hits intersecting an exon; orange tiles, hits on the opposite strand). Only genomes from the Ectocarpales clade seem to display LRR units on the opposite strand of LRR-ROCO loci. Within the order, loci carrying them can be observed on both of the LRR-ROCO clades. Still, only a portion of the genes from Ectocarpales display this feature, which points to a recent acquisition at some point in the evolution of the gene family.

### Orthologous loci with opposite-strand units have lost repeat order

To ask how these loci change over time, we compared *Ectocarpus* sp. 32 loci with their orthologues in *E. siliculosus*, which diverged an estimated 8.80 million years ago (Denoeud et al., 2024). Orthologues were identified as reciprocal best hits, and the reciprocal best hits of the 10 upstream and 10 downstream genes were used to ensure that the same syntenic region was being compared. Every LRR unit of a locus was then scored against every unit of its orthologue (Figure 2, 3).

**Figure 2:**
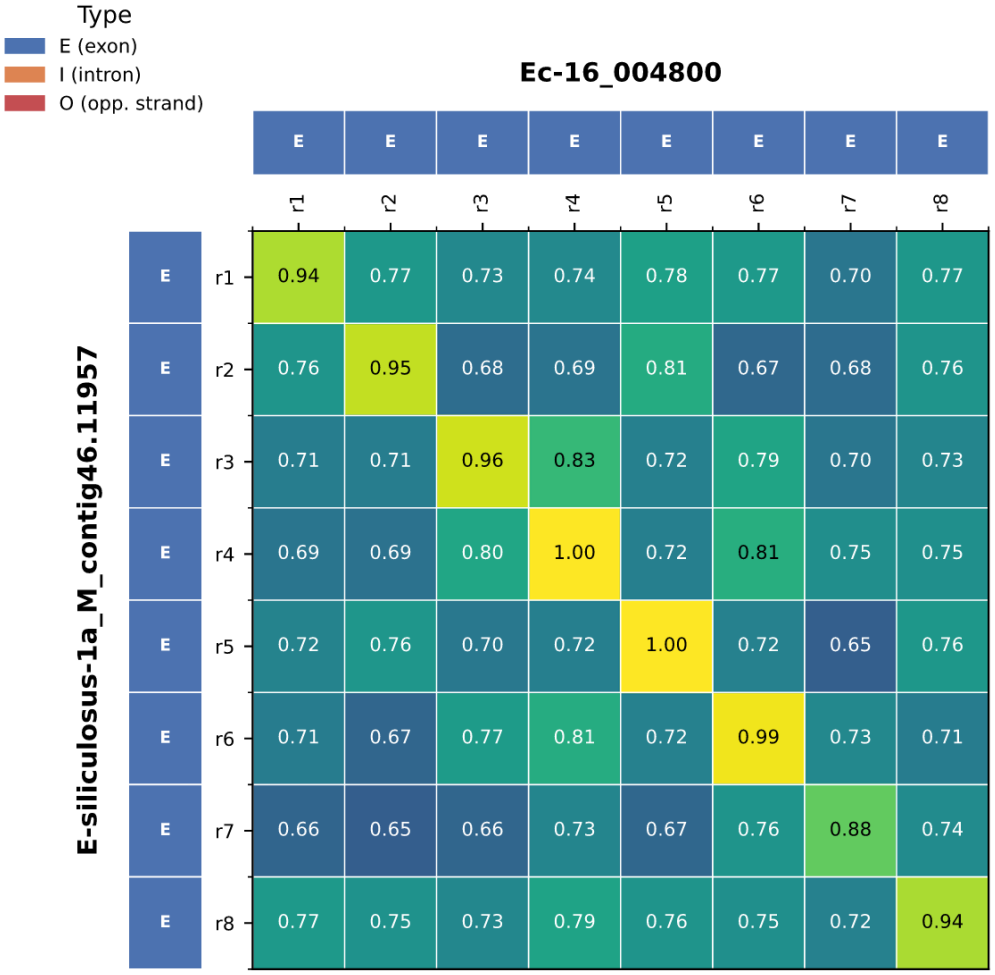
Repeat vs. repeat similarity matrix for Ec-16_004800 from *E. sp*.*32* and the corresponding *E. siliculosus* ortholog. *E. sp. 32* loci (columns, r1–r8) against *E. siliculosus* loci (rows, r1–r8). Repeat order follows a walk across the loci starting at N-ter and finishing at C-ter. Cells show weighted normalised BLOSUM62 similarity (1.0 = identical). Margin tiles indicate repeat type (E, exon; I, intron; O, opposite strand).

**Figure 3:**
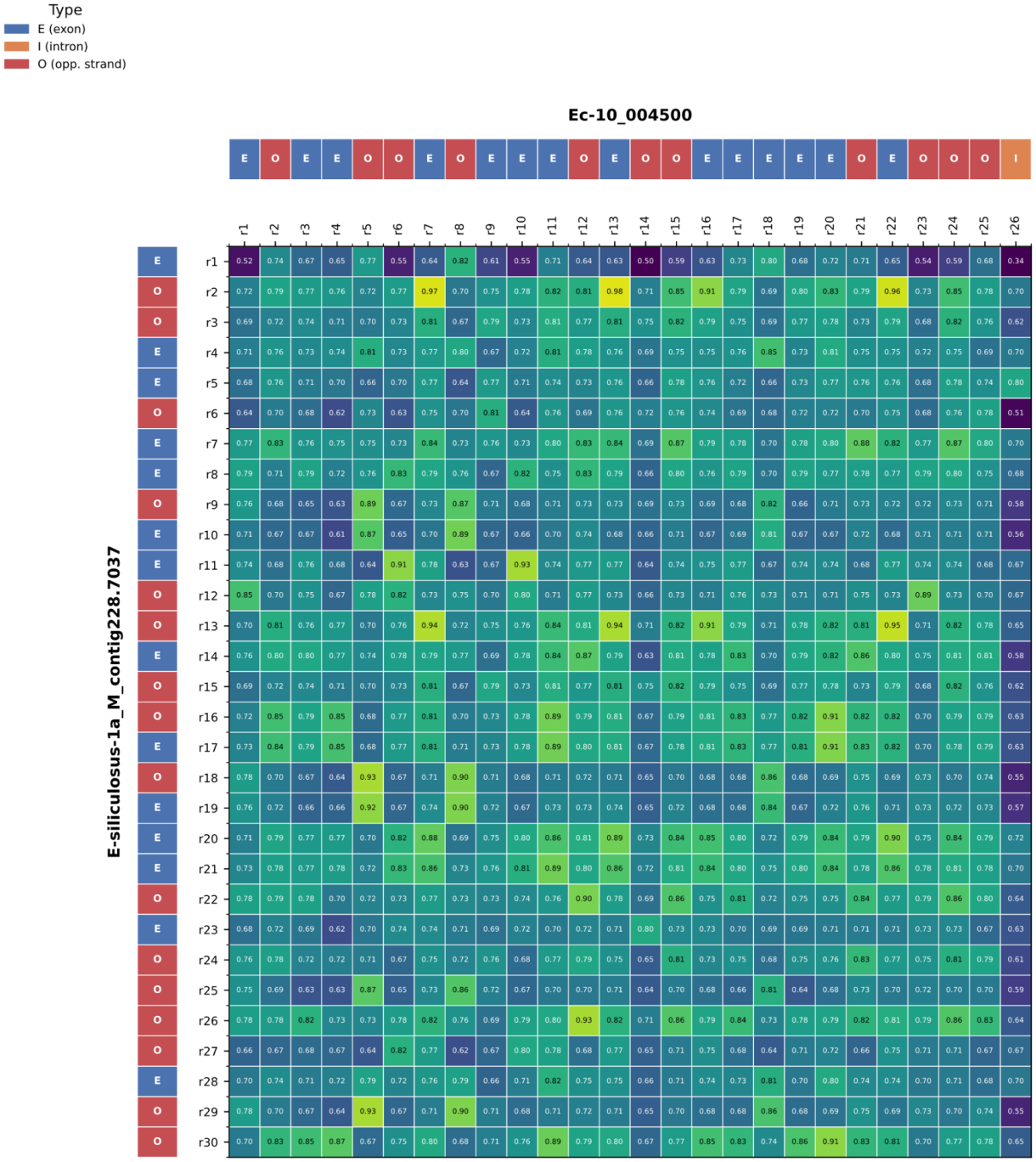
Repeat vs. repeat similarity matrix for Ec-10_004500 from *E. sp*.*32* and the corresponding *E. siliculosus* ortholog. *E. sp. 32* loci (columns, r1–r26) against *E. siliculosus* loci (rows, r1–r30). Repeat order follows a walk across the loci starting at N-ter and finishing at C-ter. Cells show weighted normalised BLOSUM62 similarity (1.0 = identical). Margin tiles indicate repeat type (E, exon; I, intron; O, opposite strand).

For loci without LRR units on the opposite strand (Ec-16_004800, Figure 2), the similarity matrices show a visible diagonal: repeat order matches the corresponding position on the compared orthologue, and nucleotide dotplots show no recognisable rearrangement. On the contrary, loci carrying opposite-strand units (Ec-10_004500, Figure 3) do not display a diagonal. Conservation of repeat order is lost, yet individual units still find highly similar counterparts in the orthologous locus, at unrelated positions and in either orientation. These rearrangements therefore seem to accumulate at a faster rate than speciation within the genus.

Highly conserved units out of positional context are also found within a single genome, which is another strong line of evidence for exon shuffling. LRR pHMM hits from *Ectocarpus* sp. 32 were clustered at 90% similarity over 100% of the sequence, that is, at least 22 of 24 identical residues. These clusters were used to select groups of similar exons for further analysis.

### A conserved palindromic terminus delimits the shared LRR units

Units from the high-identity clusters were extracted and their sequence was extended to search for further homology, as illustrated in Figure 4a. These “intron::lrr_unit::intron” constructs were aligned. The alignment showed that sequence conservation peaks at the 72 bp LRR “core” and slowly decreases over both the 5′ and 3′ introns with distance from the core. This decrease is interrupted by a conserved palindromic motif found in both introns (Figure 4b, Figure 5). The 3′ copy of the motif sits about twice as close to the LRR exon as the 5′ copy.

**Figure 4:**
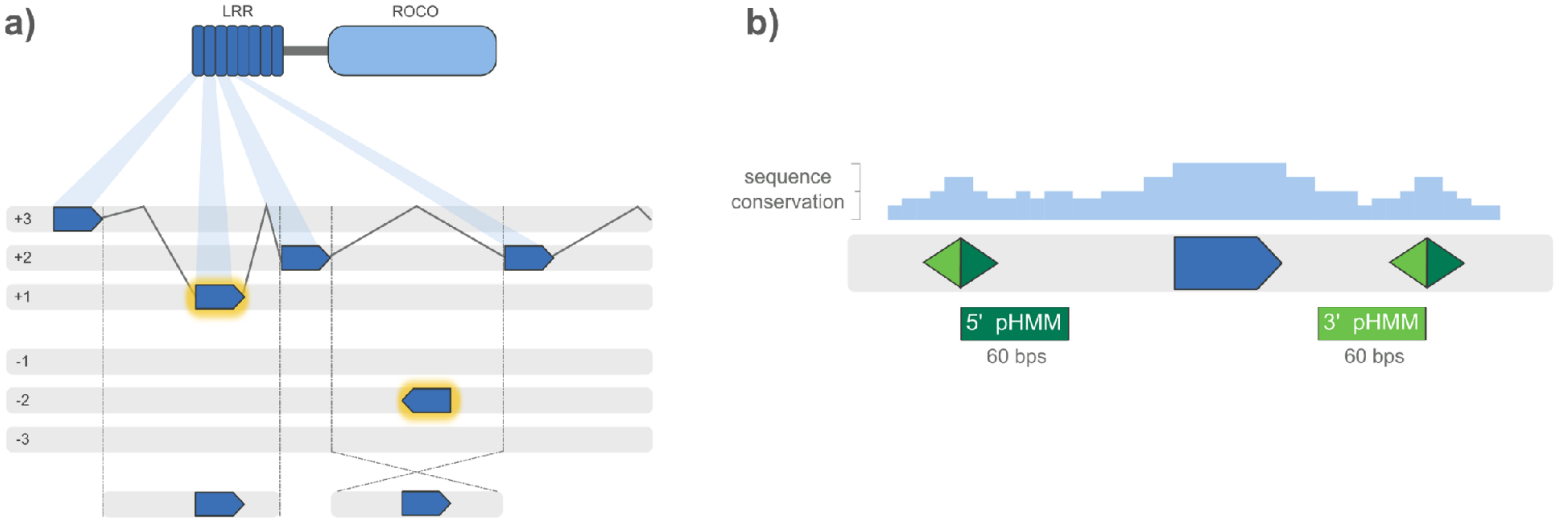
a) Extraction of highly similar LRR units. Units (blue arrows) across the six reading frames of a locus; those found on high-identity clusters were extracted including their flanking sequence, from the end of the upstream unit to the start of the downstream one, and reverse-complemented if antisense. b) Representation of a consensus 5arm::lrr_unit::3arm construct, showing the conservation profile and the position of the two termini pHMMs (60 bp each). Triangles represent the palindromic motif. This representation was created based on the curated alignment containing over 180 units.

**Figure 5:**
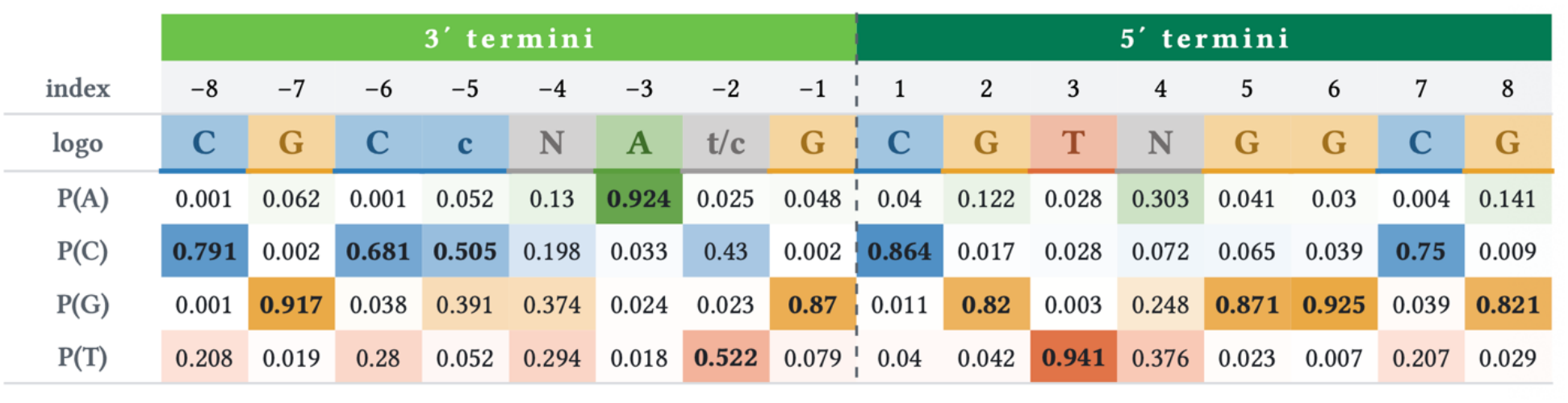
Logo and frequencies from the palindromic motif that was observed in the arms of the shuffling LRR units. The curated final alignment consisted of 180 LRR “5arm::lrr_unit::3arm” units. Both termini were trimmed until sufficient sequence conservation was observed. The logo below corresponds to the first (5′ termini) and last (3′ termini) 8 bases of the alignment. All positions have an occupancy above 95% across the 180 units in the alignment.

Two pHMMs, one from each “intron” arm, were generated from these constructs and used to scan for additional homologous sequences. In Ectocarpus sp. 32, iterative searching and model refinement recovered 206 5arm::lrr_unit::3arm units. The overwhelming majority were found forming arrays as the LRR domains of many LRR-ROCO loci and two LRR-kinase loci. In 58.2% of the constructs the LRR unit is in the same sense as the gene, while in the other 41.8% it is encoded on the antisense strand.

Mapped back onto the phylogeny, loci whose introns show homology to the unit termini (black circles, Figure 1), occur on both LRR-ROCO clades, and again represent only a portion of the Ectocarpales genes.

Across genomes, Ectocarpales are the clade with the highest number of termini hits. All analysed genomes within the order display a considerable number of matches (between 100 and 400 at an E-value < 1e-05), with Ectocarpaceae and Scytosiphonaceae at the higher end. Laminariales show an order of magnitude fewer hits, and termini matches were only observed in S. latissima, M. pyrifera and A. esculenta; closely related species such as S. japonica and U. pinnatifida show none.

## Conclusion

The brown algal LRR-ROCO family split into two clades before the Phaeophyceae emerged, but the signs of LRR exon shuffling appeared much later. LRR units on the opposite strand, and introns homologous to the shuffling-unit termini, occur only in the Ectocarpales. Even there, they are found in only a subset of loci, from both clades. In these loci, repeat order has been lost since *Ectocarpus* sp. 32 and *E. siliculosus* diverged, while individual units persist at new positions and in either orientation. The shuffled units share a defined structure: a single LRR exon flanked by conserved intronic arms, each carrying a palindromic motif. Such motifs recall the terminal inverted repeats of DNA transposons. This raises the possibility that the units are moved by a transposon-derived or recombination-based mechanism, giving the Ectocarpales a way to reshuffle the recognition surface of a candidate immune receptor family.

## Funding

This work was supported by the HORIZON–MSCA-2022-DN program (PHABB, Grant Agreement No 101120280).

## Notes

### Competing Interest Statement

The authors have declared no competing interest.

